# The allelic architecture of the urban admixed Uruguayan population

**DOI:** 10.64898/2026.12.10.772877

**Authors:** Silvana Pereyra, Mónica Cappetta, Lucia Brignoni, Julio Magliano, Mónica Sans, Carolina Bonilla, Bernardo Bertoni

## Abstract

Admixed Latin American populations remain underrepresented in genomic reference resources, limiting characterization of ancestry, diversity, and rare functional variation in these groups. Here we used low-pass whole-genome sequencing with statistical imputation to characterize 50 unrelated Uruguayan individuals. Ancestry estimation using complementary methods confirmed a trihybrid structure in which European ancestry predominates but African and Native American contributions were supported by both ADMIXTURE and qpAdm. Patterns of nucleotide diversity and allele frequency point to a demographic history of population expansion following a founder bottleneck. Mean genomic *F_ROH_* substantially exceeds historical estimates of genealogical inbreeding in Uruguay, consistent with autozygosity derived predominantly from the reduced effective population size of the founding colonial population rather than from recent recorded consanguinity. Analysis of allele-sharing with the 1000 Genomes reference panel showed that variant differentiation concentrates at the low end of the frequency spectrum, and 338 rare, predicted high-impact candidates among them were annotated against gnomAD and ClinVar. Together, these results underscore the value of genome-wide sequencing approaches for characterizing historically underrepresented, admixed populations and informing ancestry-aware disease-risk assessment and genetic counseling.

## Introduction

The colonization of the Americas was a migration process that resulted in a significant alteration of the genetic composition of the region’s indigenous populations. Admixture in Latin America is among the most pervasive forces that have shaped diversity across the continent, but the process was markedly heterogeneous. The demographic composition of Latin American populations is characterized by a variety of genetic influences, including significant contributions from both Native American and European lineages. In some populations, the prevalence of Native American ancestry is notable, as in central and southeastern Mexican populations (50-70%) or Peruvian populations (60-90%) (1–3). While in others, a substantial proportion of individuals possess a notable degree of European ancestry like in urban Argentinian or Uruguayan populations (65-80%) (4,5). This heterogeneity is evident both between and within countries. Self-classification obscures the variable genetic diversity present among Latin American populations. Ancestry proportions vary widely among self-identified “white” individuals in Chile, Mexico, and Brazil: Native American ancestry exceeds 40% in “white” Chilean and Mexican samples but falls below 10% in southern Brazil, while African ancestry reaches 24% in northeastern Brazil versus <10% elsewhere (6,7). Comprehension of the genetic diversity of the Americas yields a range of evolutionary, anthropological, and biomedical implications. Nevertheless, self-identified racial categories such as “black” or “brown” are significant indicators of a history marked by discrimination and socioeconomic disadvantage, which must be duly considered in biomedical research (6).

The unique demographic histories of these populations have shaped their distinct genetic structures. The presence of rare variants or singletons in admixed populations remains a relatively understudied phenomenon in Latin America. The SABE cohort, which is a sample of an urban admixed population from São Paulo, Brazil, demonstrates that 20% of mobile elements are unique to the population, and 6% are singletons (8). The admixture process generated conditions conducive to strong genetic bottlenecks or genetic drift, which whole genome sequencing has helped reveal, and the consequences can be seen in the presence of privative variants (9). The presence of novel variants of the *BRCA1* and *BRCA2* genes has been documented in various South American countries, highlighting the need for further research in this region (10).

Uruguay presents a distinctive case within this landscape. Its Native American populations were demographically small. The current population’s composition is largely influenced by historical and sociological factors, including significant immigration from Europe and, to a lesser extent, Africa, as well as government policies aimed at the physical and cultural eradication of Native Americans. Indeed, until the 1990s, Uruguay was regarded as a European transplant population, with a self perception as “white” as high as 93% (11). However, subsequent to the seminal work of Sans et al. (12), this perception has undergone a transformation. The Uruguayan population exhibits discernible contributions from both Native American and African ethnic groups. Subsequent publications demonstrate that the admixture process was deeper than expected, revealing a well-described phenomenon of directional mating. The genetic composition of the population was predominantly influenced by Native American women. The autosomal contribution of Native Americans ranges from 10% to 15%, while the maternal contribution varies from 35% to 64% (5,13–15). It is anticipated that Native American genome signatures will be prevalent in the population.

In general, the admixed genome is indicative of the local and migrant ethnic groups to which the admixed population belongs. However, there is an absence of records or physical evidence that can be used to trace the lineage of the ancestral ethnic groups that once populated the Uruguayan region. The field of paleogenomics has played a crucial role in the study of genetic information, as have genealogical studies aimed at verifying the ancestry of individuals (16–18). The most salient aspect, however, pertains to the characteristic features of the genome structure, a consequence of the migration process that has shaped the demographic composition of the Uruguayan population.

Despite this progress, prior work on Uruguayan ancestry has relied primarily on uniparental markers, low-density SNP arrays, or targeted panels. Outside clinical diagnostic settings, whole-genome sequencing of the Uruguayan population has been limited to 10 individuals self-identifying as Charrúa, selected to study Indigenous ancestry (19). Here we use low-pass whole-genome sequencing with statistical imputation to characterize 50 Uruguayan individuals against 1000 Genomes reference superpopulations and a South American Indigenous panel. The demographic history and evolution since the conquest of this historically underrepresented population is evident in the presence of both common and rare variants.

## Material and methods

### Samples and Collection design

We analyzed a subsample of 50 genetically unrelated Uruguayan women: 38 that belong to the cohort from the breast cancer case-control study reported in Bonilla et al. (5), and 12 recruited for this study. The samples were collected from different health institutions across the country, ensuring that all regions of Uruguay are represented (Table S1).

After obtaining written informed consent from all participants of the study, peripheral blood was drawn for DNA extraction and participants answered an interview-based questionnaire to record epidemiological information. All human samples included in the study were handled in accordance with the tenets of the Declaration of Helsinki. The procedures followed were approved by the ethics committee of the Facultad de Medicina of the Universidad de la República, Uruguay (Reference numbers: 071140-000439-06, 070153-000048-23).

### Low-pass whole-genome sequencing, alignment and Variant calling

We employed a low coverage strategy (4x) with a chromosome coverage of more than 90%. We used the GATK (20) best practices pipeline for germline short variant discovery in whole genome sequencing data, adapted from the NYU Langone Gencore tutorial (https://gencore.bio.nyu.edu/variant-calling-pipeline-gatk4/).

All reads were aligned to the GRCh38 primary assembly reference genome (Gencode release 33). After removing PCR duplicates, alignment and coverage metrics were collected with Picard (21) and Samtools (22). SNPs variants were excluded using standard hard-filtering thresholds (QD < 2.0, FS > 60.0, MQ < 40.0, SOR > 4.0, MQRankSum < -12.5, ReadPosRankSum < -8.0). Two rounds of Base Quality Score Recalibration (BQSR) were applied. Only the filtered SNPs were retained for downstream analysis. Sequencing data was imputed using GLIMPSE2 v2.0.0 (23), against the 1000 Genomes Project NYGC high-coverage release (GRCh38) (24). Each sample was imputed individually against the reference panel. No additional INFO-based filtering was applied post-imputation. Functional annotation of variants was performed using SnpEff (v5.3a) (25), with the hg38 database.

### Diversity statistics and runs of homozygosity

Observed (Ho) and expected (He) heterozygosity, along with the inbreeding coefficient (F), were calculated for the 50 Uruguayan samples using PLINK’s --het command. The inbreeding coefficient (F) was estimated on an LD-pruned set of common variants (--maf 0.05,--indep-pairwise 50 5 0.2), yielding 136,286 autosomal variants. Nucleotide diversity and Tajima’s D statistic within the Uruguayan cohort were calculated with VCFtools (26) on the all-sites callset obtained after removing variants with more than 5% missingness (--geno 0.05). Runs of homozygosity (ROH) were identified in filtered genotype data with PLINK v1.9. ROH segments were detected with the following parameters: minimum 50 SNPs per segment (--homozyg-snp 50), sliding window of 50 SNPs (--homozyg-window-snp 50), maximum one heterozygous call per window (--homozyg-window-het 1), maximum five missing calls per window (--homozyg-window-missing 5), and minimum segment length of 500 kb (--homozyg-kb 500). The inbreeding coefficient *F_ROH_* was calculated as the total ROH length divided by the total analyzable autosomal genome length (2,712.22 Mb, calculated as the sum of GRCh38 autosomal chromosome lengths minus centromeric regions, based on UCSC GRCh38 cytoBand coordinates).

### Population structure and ancestry estimation

To contextualize the Uruguayan population’s genetic diversity, genomic variants from the 50 Uruguayan samples were integrated with available variant data from the 1000 Genomes Project (NYGC high-coverage release, 3,202 individuals from five superpopulations: AFR, AMR, EAS, EUR, SAS) and 229 South American Indigenous individuals (SAM) (27). SAM individuals comprehend 11 groups from Meso and South America, namely, Tzotzil from Chiapas (SAM_CA); Cashibo, Shipibo, Huambisa, Ashaninka, and Yanesha from Peruvian Amazon (SAM_AZ); Quechua, Aymara, and Uros from the Peruvian Andes, and Aymara from the Bolivian Andes (SAM_AN); and Wichi from the Gran-Chaco (SAM_SA).

Before the integration, variants underwent filtering via PLINK (v1.9.0-b.7.7) (28), which consisted of various steps: discarding any with more than 5% missingness (--geno 0.05), retaining only SNPs with a MAF (minor allele frequency) of at least 1% (--maf 0.01), and retaining autosomal and biallelic variants (-autosome -biallelic-only strict). LD pruning was then performed to derive an independent SNP set with a window size of 50 SNPs and an r² threshold of 0.1 (--indep-pairwise 50 10 0.1).

To ascertain the population structure of the Uruguayan samples in the context of the 1000 Genomes and SAM population, Discriminant Analysis of Principal Component (DAPC) and ADMIXTURE (v1.3.0) methods were used (29,30).

For DAPC, a merged dataset containing the filtered Uruguayan samples, 1000 Genomes individuals, and SAM individuals was created. The AFR population was subdivided in African Americans (AFR_AA) with ASW and ACB populations, the Mandinka group (AFR_MA) with GWD and MSL, and the Volta Niger group (AFR_VN) with ESN, LWK and YRI. The EUR population was subdivided in SouthWest Europeans (EUR_SO) with IBS and TSI populations, and EUR_NE with CEU, GBR and FIN populations. Prior to merging, strand inconsistencies were corrected using --flip, and 27 triallelic variants were excluded to ensure a clean biallelic dataset. DAPC was implemented using the adegenet package (v2.1.10) (31) in R v4.4.2 (32), and visualised using ggplot2 (33).

Ancestry proportions were estimated using ADMIXTURE in unsupervised mode for K = 2–4. The choice of K = 3 as the primary reporting value was motivated by the known trihybrid composition of Uruguayan populations, reflecting European, African, and Native American sources documented in the literature.

Formal admixture modelling was performed using qpAdm as implemented in ADMIXTOOLS2 (v2.0.10) (34). The Uruguayan cohort was treated as the target population. Source (left) populations were European (EUR: IBS, TSI, FIN, GBR, CEU; n = 511), African (AFR: GWD, YRI, ESN, ACB, MSL, LWK, ASW; n = 890), and South American Indigenous (SAM: 229 individuals from (27)). East Asian populations (CHB, JPT, CHS; n = 370) served as an outgroup (right population). F2 statistics were computed across 52,827 autosomal SNPs using extract_f2() with auto_only = TRUE. Model fit was assessed by the f4-rank test; the three-source model was accepted if not rejected (p > 0.05) and all three sources were statistically necessary, defined as significant worsening of model fit upon removal of any single source (p < 0.05). Ancestry proportion estimates and standard errors were obtained by block jackknife as implemented in ADMIXTOOLS2.

### Allele-frequency differentiation across superpopulations

The overlap of genetic variants among the different population groups was analyzed. Variants with allele frequency ≥5% in the Uruguayan cohort were compared against corresponding frequencies in each 1000 Genomes Project superpopulation. For each variant, presence/absence in a population was defined as allele frequency (AF) ≥5% in that population. Distinct (non-overlapping) intersections across the six populations were computed using the ComplexHeatmap package(35) in R, with intersections visualized as an UpSet plot.

### Singleton identification and functional annotation

Allele frequencies in the Uruguayan cohort were compared against the five super-populations of the 1000 Genomes Project. Singletons in the Uruguayan cohort were defined as alternate alleles observed once across the 100 autosomal chromosomes of the cohort (AC = 1), derived from genotypes recomputed with bcftools +fill-tags on the unfiltered call set. Comparison against the 1000 Genomes Project was performed on the full 3,202-sample NYGC high-coverage release using the panel’s full-cohort superpopulation allele-frequency annotations, matched on chromosome, position, reference and alternate allele after decomposition of multiallelic records with bcftools norm -m-any. As the cohort is admixed, expected frequencies were computed as an ancestry-weighted combination of superpopulation frequencies using the qpAdm point estimates.

Singleton variants were functionally annotated with SnpEff. Singleton high-impact variants were cross-referenced against population allele frequency databases using gnomAD v4.1 genomes and exomes (queries via S3 streaming), and dbSNP build 156 for variant registration status.

HIGH-impact singleton positions were tested for association with runs of homozygosity (ROH; PLINK v1.9 --homozyg, 500 kb minimum). Per-individual ROH segments were merged with bedtools merge (v2.31.0)(36) into a cohort-wide union footprint (1,198,718,884 bp; 44.2% of the 2,712,220,000 bp centromere-masked autosomal length used for *F_ROH_*). Overlap between this union and the 490 canonical-transcript HIGH-impact singleton positions was determined by exact coordinate matching and tested against the genome-wide ROH fraction (exact binomial test) and against a null of 1,000 chromosome-matched random draws from the full singleton set (n = 3,670,776).

Images were created using the package ggplot2 (33) on R version software 4.4.2 (R Core Team, 2024).

## Results

Low-pass whole-genome sequencing was performed on 50 individuals at a mean coverage of 4.49x (± 0.27 SD; range: 3.14–4.64x). A mean of 99.9% (IQR 99.89–99.94%; range 77.1–99.98%) of reads were successfully mapped to the GRCh38 reference genome, with a mean duplication rate of 0.81% (± 0.44 SD). Per-sample sequencing metrics are provided in Table S2.

Following low-pass sequencing, genotype imputation was performed using GLIMPSE2 against the 1000 Genomes Project NYGC high-coverage release (GRCh38), yielding 63,911,361 imputed variant sites across 50 samples. For population genomic analyses, variants in the Uruguayan dataset were filtered to MAF ≥ 1%, restricted to autosomal biallelic sites, and LD-pruned, retaining 1,825,444 independent SNPs.

Nucleotide diversity was estimated for the filtered Uruguayan-only dataset (n = 50) on the missingness-filtered all-sites callset (no MAF or LD-pruning filtering) in 100 kb sliding windows with 50 kb steps across all autosomes. A total of 54,965 windows containing at least one variant were retained for analysis (Table 1). The genome-wide mean nucleotide diversity (π) in the Uruguayan cohort was 8.2 × 10⁻⁴ (Table 1), a value between 1000 Genomes Project AMR (π = 8.3 × 10⁻⁴) and EUR (π = 7.9 × 10⁻⁴), and lower than AFR (π = 10.6 × 10⁻^4^) superpopulations, calculated under identical parameters. Per-chromosome mean π values ranged from 7.5 × 10⁻⁴ (chr1) to 9.4 × 10⁻⁴ (chr19), without evidence of large systematic differences across autosomes. As expected, within the MHC, a mean π was 2.6 × 10⁻³: approximately 3.2-fold higher than the genome-wide mean.

**Table 1.** Summary of population genomic diversity statistics for the Uruguayan cohort (n = 50).

| **Metric** | **Value** |
|---|---|
| ***Nucleotide diversity*** |  |
| Global mean π (per site) | 8.2 × 10<sup>−4</sup> ± 3.97 × 10<sup>−4</sup> |
| ***Tajima's D*** |  |
| Global mean Tajima's D | −0.333 ± 0.766 |
| Median Tajima's D | −0.276 |
| % windows with D < 0 | 65.9% |
| % windows with D > 0 | 34.1% |
| ***Heterozygosity*** |  |
| Mean observed heterozygosity (Ho) | 0.0993 ± 0.0038 |
| Mean expected heterozygosity (He) | 0.0957 (± < 0.001) |
| Mean F (--het) | −0.0644 ± 0.0164 |
| Median F (--het) | −0.0617 |
| Range F (--het) | −0.1192 to −0.0333 |
| ***ROH and F<sub>ROH</sub> summary statistics*** |  |
| Mean ROH segments per individual | 77.06 ± 13.24 |
| Mean total ROH length (Mb) | 58.8 ± 10.93 |
| Median total ROH length (Mb) | 58.4 |
| Range total ROH length (Mb) | 34.7–91.2 |
| Median ROH segment length (Mb) | 0.63 |
| Range segment length (Mb) | 0.50–6.31 |
| Mean *F<sub>ROH</sub>* | 0.0217 ± 0.0040 |
| Median *F<sub>ROH</sub>* | 0.0215 |
| Range *F<sub>ROH</sub>* | 0.0128–0.0336 |
| Total autosomal genome analyzed (Mb) | 2,712.22 |

π, pairwise nucleotide diversity estimated in 100 kb sliding windows. Tajima's D computed in 100 kb windows. ROH, runs of homozygosity (minimum length 500 kb); *F<sub>ROH</sub>*, proportion of the autosomal genome (L\_genome = 2,712.22 Mb) contained in ROH ≥ 500 kb.

Tajima’s D in the Uruguayan cohort was left-skewed (mean = −0.333 ± 0.766, median = −0.276), with 65.9% of windows showing negative values (Table 1).

Across 50 individuals, the mean number of ROH segments per individual was 77.06 (range: 46 - 114), with a mean total ROH length of 58.8 Mb (median: 58.4 Mb; range: 34.7 - 91.2 Mb) (Table 1). The mean *F_ROH_* was 0.0217 (median: 0.0215; maximum: 0.0336, minimum: 0.0128). One individual showed total ROH exceeding the mean + 2 SD threshold (Figure 1). The maximum total ROH length observed was 91.2 Mb (*F_ROH_* = 0.034).

**Figure 1.**
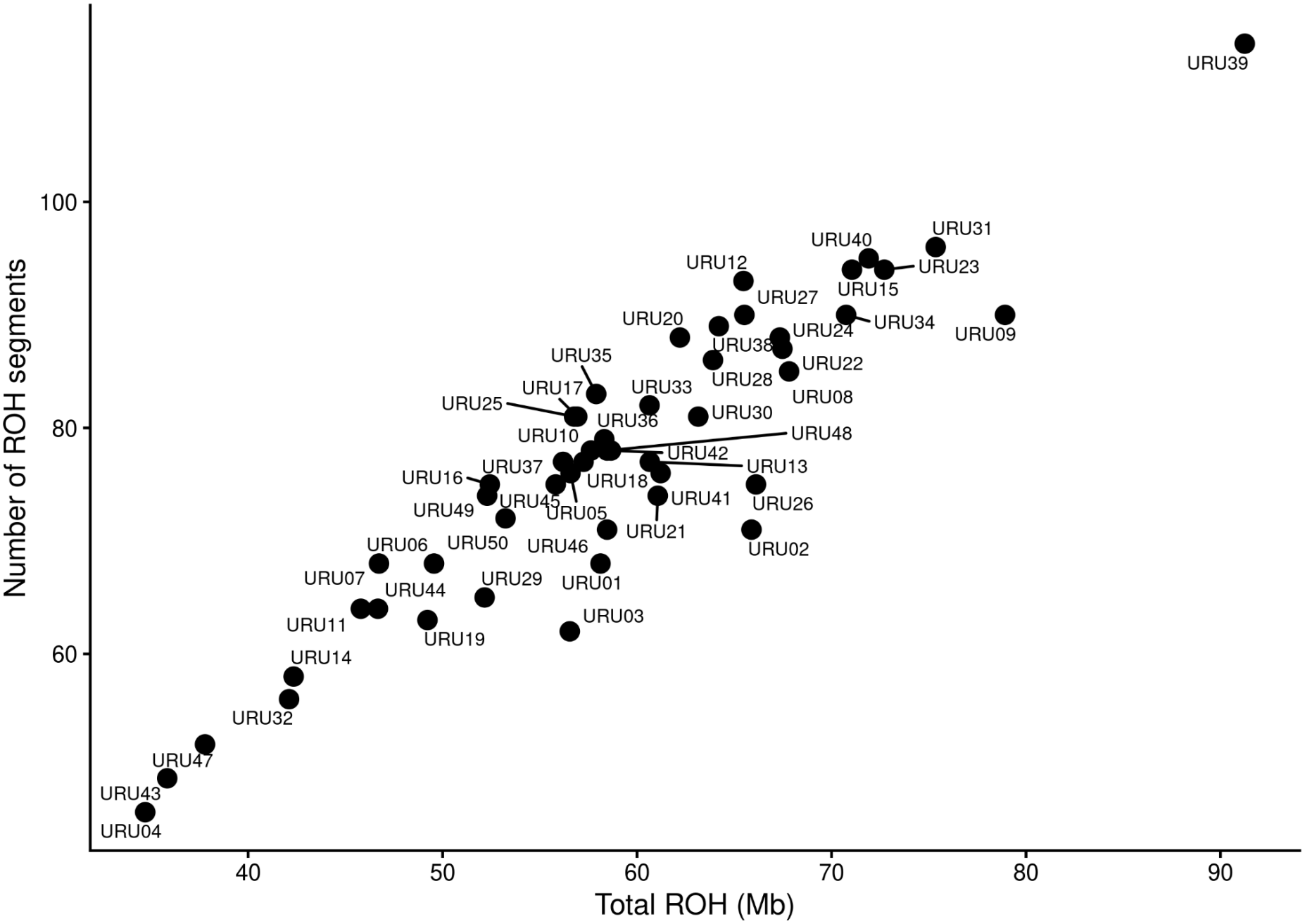
Number of runs of homozygosity (ROH) segments and total ROH length per individual in the Uruguayan cohort.

The majority of ROH segments (95.0%) fell in the 0.5 - 1.5 Mb range. Segments between 1.5 - 4 Mb were detected in 96% of individuals (48/50) but comprised only 4.8% of total segments. Seven segments in the 4 − 6.5 Mb range were observed across 7 individuals (one per individual). No segments exceeded 10 Mb.

The inbreeding estimation F statistic (PLINK --het) was negative in all 50 individuals (mean F = −0.0644 ± 0.0164; range −0.1192 to −0.0333).

To assess the structure and the genetic ancestry of the Uruguayan cohort in a global context, DAPC was performed on the merged dataset comprising Uruguayan samples, SAM individuals and reference populations from the 1000 Genomes Project NYGC high-coverage release (AFR, EUR), for a total of 1681 individuals. Intersection with the 1000 Genomes and SAM reference panels yielded a final set of 53,138 variants across 1,681 individuals used for DAPC, after strand-flip correction and exclusion of triallelic sites. From the Principal Component Analysis previous to the Discriminant Analysis, 900 components (>90% of total variance) were chosen to maximise the separation between groups. At the end, five clusters were retained. In Figure 2, the Uruguayan samples (URU) clustered predominantly within the European (EUR) reference population, with a subset of individuals showing admixture signals towards the African (AFR) or South American (SAM) cluster.

**Figure 2.**
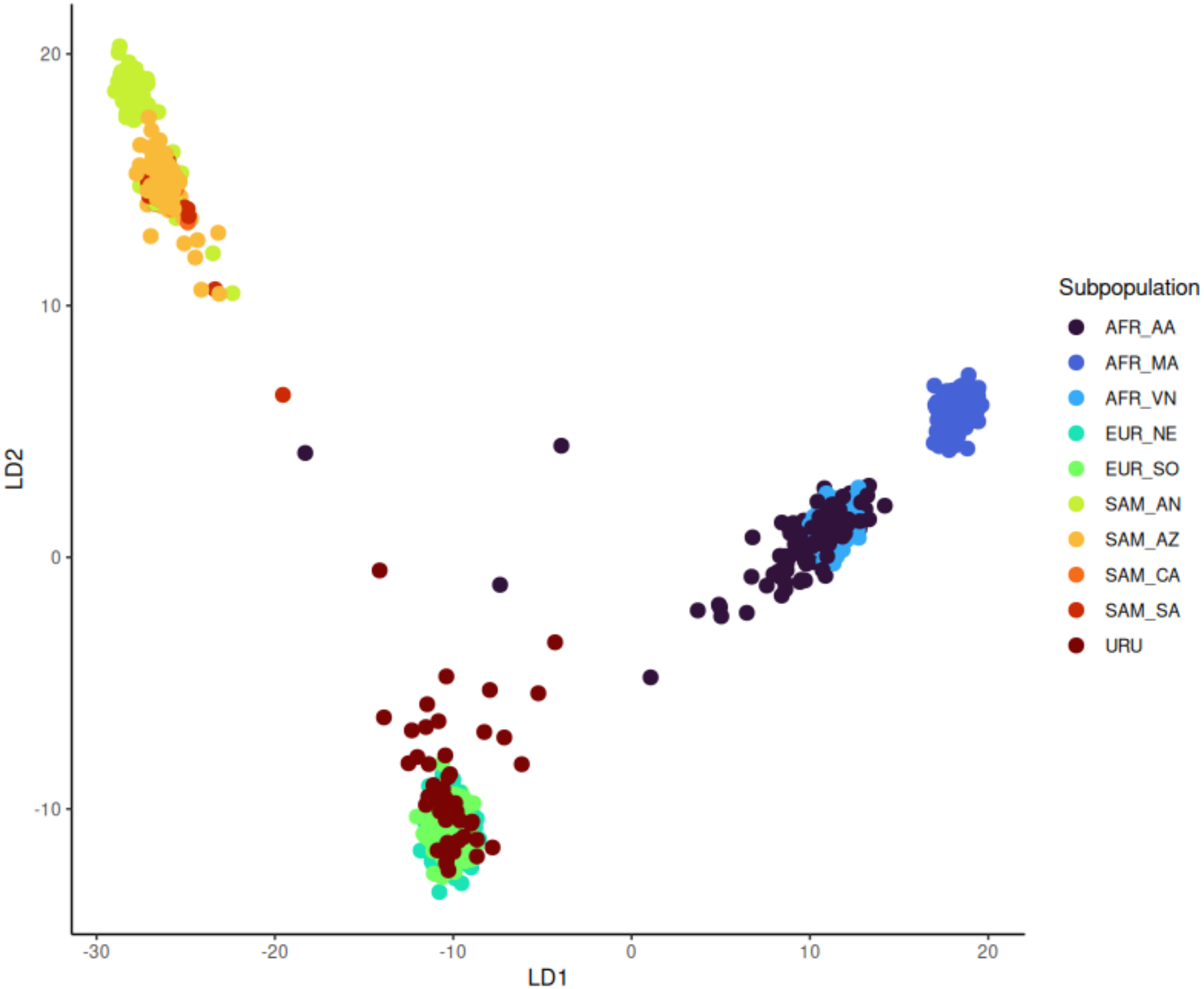
Discriminant analysis of the Uruguayan population and the populations from the 1000 Genomes Project and SAM groups, grouped into subpopulations. The Afro Americans are from ACB and ASW (AFR_AA), MSL and GWD from the Mande family language (AFR_MA), ESN, LWK and YRI from Bantu family language (AFR_VN), CEU, FIN and GBR from North Europe (EUR_NE), IBS and TSI from Mediterranean Europe (EUR_SO), Andean populations (SAM_AN), Amazonian populations (SAM_AZ), Native Americans from Central America (SAM_CA), Native Americans from South America (SAM_SA) and the Uruguayan cohort (URU).

Unsupervised ADMIXTURE at K=3 identified three ancestry components in the URU cohort consistent with European, African, and South American Indigenous origins. Mean ancestry proportions for URU individuals were 83.0 % (EUR), 10.1 % (SAM), and 6.9 % (AFR) (Table S1, Figure 3).

**Figure 3.**
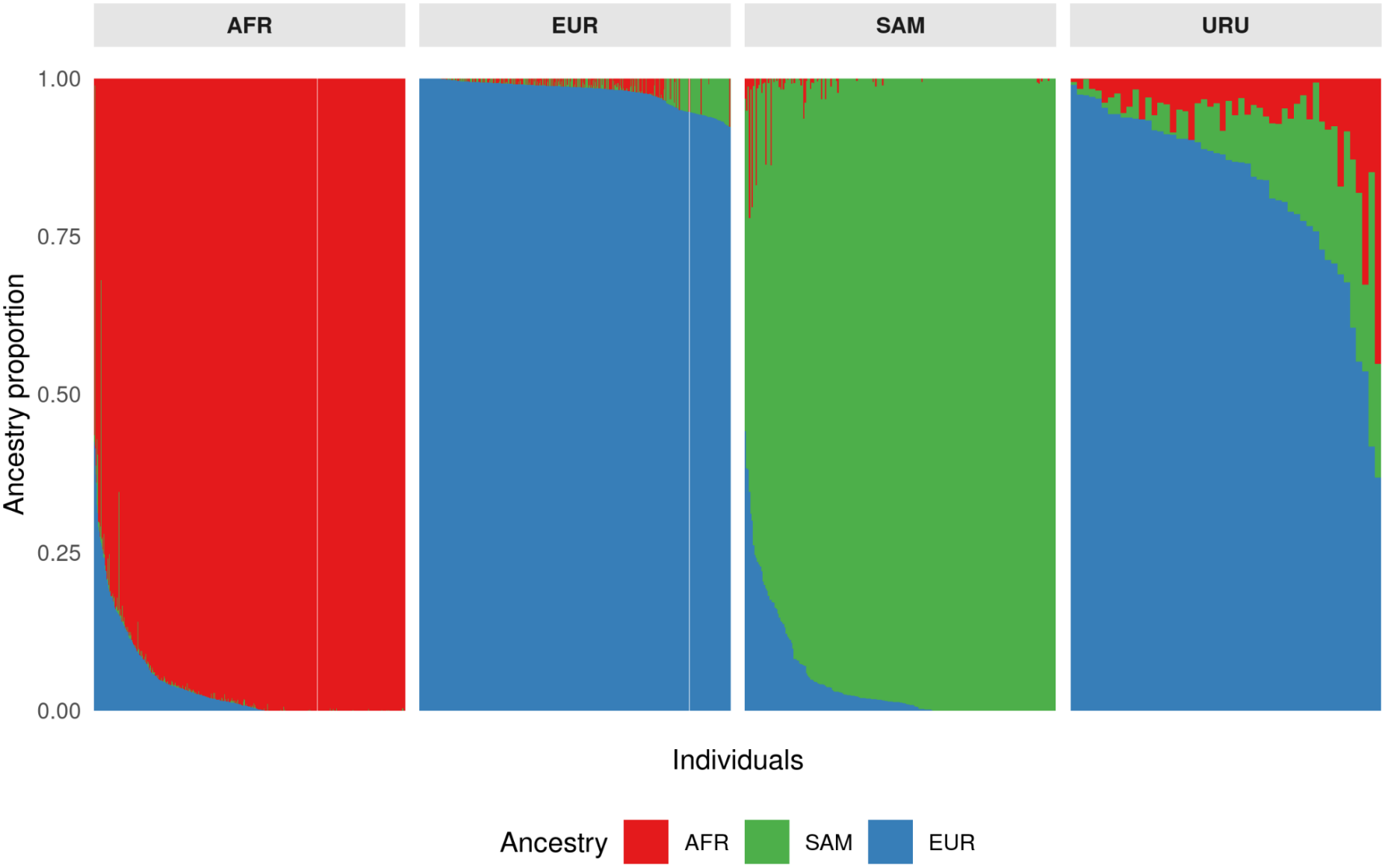
Unsupervised ADMIXTURE analysis (K=3) of the Uruguayan cohort. Each bar represents one individual.

Formal admixture modeling with qpAdm (ADMIXTOOLS2), using East Asian populations (CHB, JPT, CHS) as phylogenetic outgroups, estimated mean ancestry proportions of 67.5 % EUR, 17.6 % AFR, and 14.9 % SAM. The three-source model was not rejected (f4rank = 2), and all three source populations were statistically necessary: removing any single source significantly worsened model fit (EUR: p = 0.010; AFR: p = 0.003; SAM: p = 0.004). No two-source model was adequate (all p < 0.05), confirming that the three ancestry contributions are independent and non-redundant.

Variant sharing with the five 1000 Genomes superpopulations (n = 3,202) was evaluated across a range of frequency thresholds (1–10%). The proportion of URU variants absent from all five superpopulations at a given threshold declined with threshold stringency (from 12.0% at 1% to 1.18% at 10%). At a 5% threshold, the largest intersection comprises 4,513,887 variants shared across URU and all five reference superpopulations (Figure S1). However, it was observed that a total of 132,821, out of 6,785,946 URU variants exhibiting an AF of ≥5% (1.96%), remained undetected across all five superpopulations when employing the aforementioned threshold (Figure S1).

Singleton variants in Uruguayan-cohort (AC=1) reached 3,670,776 (28.8% of 12,746,985 segregating alleles). URU singletons are detected in admixed American reference populations more consistently than in any other superpopulation (21.05% with AF = 0 in AMR, versus 31.31% AFR, 39.67% EUR, 61.48% SAS, 82.24% EAS). Expected URU allele frequency was modeled as a qpAdm ancestry-weighted combination of superpopulation frequencies (AF_exp = 0.68×AF_EUR + 0.18×AF_AFR + 0.15×AF_AMR). Testing whether each observed AC=1 was significantly less probable than expected under this model (P[AC≤1 | AF_exp, AN_URU] < 0.01) flagged 24,635 singletons (0.67%) as implausibly rare given the cohort’s ancestry composition. They were predominantly AFR-driven (22,129/24,635, 89.8%; AF_exp range 0.065–0.315). Per-individual singleton burden was predominantly explained by African-ancestry proportion (Q_AFR, R²=0.98), not sequencing depth (Spearman ρ=−0.121, p=0.400).

SnpEff annotation of singleton alleles identified 490 (0.0133%) HIGH-impact variants. After filtering on genotype-probability and ancestry-expected-frequency confidence tiers, 334 were classified high-confidence (GP≥0.9, AF_exp<0.05), and 4 were ancestry-driven calls (GP≥0.9, AF_exp≥0.05). Cross-referencing these 338 HIGH-impact candidates against gnomAD v4.1 and ClinVar returned annotations for all 338 (100%) and at least one ClinVar record for 66 (19.5%). Two variants (chr16:g.2046238G>A in *NTHL1* and chr1:g.56940965G>A in *C8B*) were identified with robust, multi-submitter pathogenic classifications; both resolve to heterozygous carrier status in autosomal-recessive genes. Among the remaining 64 ClinVar-annotated variants, 46 (69.7%) carried only benign or likely benign classifications, 9 carried a VUS and/or a non-pathogenic conflicting classification, and 5 had a ClinVar entry with no associated clinical interpretation. Three additional variants (*FCGR1A*, *TGM4*, *HTN3*) carried a pathogenic or likely pathogenic classification, but each came from a single submitter without assertion criteria, unlike the multi-submitter, criteria-based classifications underlying the *NTHL1* and *C8B* findings. One variant (*IFIH1*, chr2:g.162268086C>T) showed conflicting interpretations, with both pathogenic and benign/likely benign classifications reported across submitters.

Consequence type classification among the 490 HIGH-impact singletons were splice-disrupting (n=221, 45.1%), stop-gained (n=219, 44.7%), start-lost (n=28, 5.7%), and stop-lost (n=22, 4.5%) (Table S3). Among the 334 high-confidence candidates, this composition was splice-disrupting (46.7%), stop-gained (42.8%), start-lost (6.0%), and stop-lost (4.5%). Of 490 HIGH-impact singletons, 143 (29.2%) overlapped an ROH segment called in at least one other individual, significantly less than the 44.2% expected under the genome-wide ROH footprint (binomial p = 1.17×10⁻¹¹; chromosome-matched permutation, n = 1,000, p = 0.015).

## Discussion

We conducted a whole-genome sequencing analysis in a sample of individuals from the Uruguayan population reflecting its genetic diversity. Mean nucleotide diversity (π = 8.2 × 10⁻⁴) is consistent with values reported for 1000 Genomes Project superpopulations, reflecting the predominantly European ancestry of the sample combined with additional diversity contributed by African and Native American admixture.

Results are concordant with previous analysis in the Uruguayan population. The population estimate remains close to the same values across all studies regardless of the type or number of genetic markers used. The ancestry contributions reported here are consistent with those estimated in studies employing informative ancestry markers, *Alu* elements, or blood groups. As anticipated, the observed strong European genetic contribution is contingent upon the selection of markers and the estimation models employed (5,13,37). The observed discrepancies can be attributed to the fundamental methodological concept underlying the qpAdm method. The qpAdm method does not rely on a predefined model of the hybrid population relative to the parental populations. Rather, it is based on a covariance matrix that is empirically estimated from the correlated allele frequency deviations between two population pairs (f-statistics) (38). This method produces more conservative estimates of admixture proportions, potentially explaining the elevated African contribution here (17.6%) (34). Conversely, the DAPC method, based on discriminant analysis, unequivocally incorporates the subjects in the Uruguayan sample within or very close to the European group. Overall, the Uruguayan population, and this sample, shows a greater European contribution, but African and Native American contributions are present reflecting the population’s admixture history. The contributions calculated from mitochondrial DNA and the Y chromosome support this trihybrid structure (5,39–41). Moreover, the analysis of specific population contributions indicates that the population may retain chromosomal regions with African or Amerindian origin (19).

While an ancestry point estimate furnishes a concise representation of the distribution across the genome of the contribution from the selected parental populations, it is evident that, on average, this contribution is homogeneous across the genome, with some regions expected to show higher-than-average dispersion around that mean. This is consistent with a stochastic process that is characteristic of the Uruguayan population. Because the Uruguayan Native American population was demographically absorbed rather than persisting as a distinct group, the Native American component detected here is necessarily a signal of historical admixture rather than something validated against a living reference population. This also explains why Uruguay’s admixture level resembles that of urban populations elsewhere in Latin America.

According to the 1996 census, 93% of respondents self-identified as “white”, whereas in 2023 this figure stood at 85% (42). This disparity can be attributed, at least in part, to a shift in self-perception, as well as a change in the categorization method employed. In 1996, the categories were based on skin color (“white”, “black”, “yellow”, “indigenous”), whereas in 2023 this was a combination of skin color (“white”) and African, Asian, or Native American ancestry. The latter may offer a partial explanation for this discrepancy in the figures; however, it is important to note that self-identified “white” individuals have no correspondence with genetic European contribution as determined here or in previous studies. This has medical implications, as studies on conditions such as haemoglobinopathies (43), cystic fibrosis (44), oculopharyngeal muscular dystrophy (45), melanoma (46), or D3 Limb-Girdle Muscular Dystrophy (47) suggest that population factors may play a role.

The negative mean Tajima’s D (−0.333) indicates an excess of low-frequency variants relative to intermediate-frequency variants, consistent with recent population expansion following a founding bottleneck of small effective size. This same demographic model is supported by the presence of rare variants and by the ROH profile. Purifying selection at functionally constrained sites may also contribute to the Tajima’s D signal (48), though the concordance across these metrics argues that demography, not selection, is the primary driver.

The ROH distribution observed in the Uruguayan sample reflects the population’s known demographic history. The dimensions of these ROHs depends on the technological approach employed, whether it be microarrays or NGS. However, segment length reflects microevolutionary processes within the population. The predominance of short segments (95% in the 0.5 - 1.5 Mb range) points to homozygosity derived from distant shared ancestry and genetic drift rather than recent inbreeding, consistent with a population founded predominantly by European immigrants who underwent rapid demographic expansion and admixture. The absence of segments exceeding 10 Mb, and a maximum total ROH of 91.2 Mb, well below the ∼300 Mb threshold for second-degree relatives (49), argues against recent consanguinity at the population level. This profile parallels western Mediterranean populations, where short-ROH predominance and low FROH likewise reflect ancient admixture rather than recent inbreeding, in contrast to populations with documented recent consanguinity (e.g., Moroccan Berbers) that show elevated long-ROH burden (50). It is also consistent with patterns across admixed Latin American groups in the 1000 Genomes Project, where ROH enrichment and length vary systematically with admixture history and proportion of Native American ancestry (51), and with earlier work showing that Latin American admixture proportions and their phenotypic correlates vary predictably by geography and ancestry source (52).

The historical demography of genealogical (α) inbreeding in Uruguay provides a useful comparison point for the ROH signal reported here. α peaked during the 19th century and persisted through the early 20th century among immigrant groups who preferentially married within their own community reaching 0.003 north of the Río Negro and 0.002 in Montevideo, before declining to 0.00005–0.0002 from the mid-20th century onward (53). These values are comparable to those reported for other Latin American populations with similar migratory histories, such as the population of Buenos Aires province, Argentina (54,55). Mean genomic *F_ROH_* in the present cohort (0.0217 ± 0.004) substantially exceeds this documented genealogical inbreeding (α = 0.002–0.003), indicating that most autozygosity in this sample predates the recorded 19th-20th century consanguinity and instead reflects the reduced effective population size (Ne) of the founding colonial population itself.

In our cohort, the positive *F_ROH_* reflects the small colonial population from which much of the country descends: a few thousand settlers in the eighteenth century, concentrated in a handful of ports and rural districts, whose descendants still share long identity-by-descent segments. Meanwhile, the negative F found reflects what happened afterwards, when European, African and Native American lineages combined and left nearly every genome more heterozygous than Hardy–Weinberg would predict. A Uruguayan genome therefore carries the founding bottleneck and the admixture that followed it at the same time.

Autozygosity has been linked to complex disease risk through unmasking of recessive alleles, altered regulatory dosage and effects at imprinted loci (56). However, in an admixed Latin American cohort, Ceballos et al. (57) found no independent effect of inbreeding on gallbladder cancer risk once ancestry, BMI and gallstone-disease genetic risk were accounted for. In the Uruguayan cohort the elevated *F_ROH_* coexists with a depletion of HIGH-impact variation inside the ROH footprint, so autozygosity does not appear to concentrate deleterious variation here, and ancestry-specific allele frequencies are the more informative axis for disease-risk assessment.

The decline in cross-population differentiation with increasing frequency threshold, together with the concentration of ancestry-linked singleton burden, suggests that rare-variant differentiation in this cohort is driven by demographic processes (small founding population size, admixture-proportion variance among individuals) rather than reflecting a fixed set of population-private alleles. The two HIGH-impact carrier findings (*NTHL1*, *C8B*) illustrate the value of rare-variant screening in this cohort while underscoring that, at the limited sample size analyzed, individual findings should be interpreted as carrier-status observations, not population-level claims.

Despite the modest sample size, this low-pass whole-genome sequencing study of the Uruguayan population identified a substantial number of population-relevant variants and detected clear demographic signatures within the genomic data, underscoring the value of genome-wide approaches in historically underrepresented, admixed populations. Extending sampling beyond the current cohort, and cross-referencing variants showing frequency differentiation in the Uruguayan cohort against additional South American panels as they become available, will help distinguish population-private alleles from those under-sampled in existing databases. These directions would refine the demographic and functional inferences presented here and support their application to genetic counseling and disease-risk studies in admixed Latin American populations.

## Description of supplemental information

**Table S1.** Demographic characteristics and genetic ancestry proportions of the Uruguayan cohort.

**Table S2.** Per-sample sequencing metrics for the 50 Uruguayan individuals (URU cohort). Total reads (M): total number of passing-filter read pairs, in millions. % Aligned: percentage of reads successfully aligned to the GRCh38 reference genome. % Duplicates: percentage of duplicate reads. Mean coverage (×): mean genome-wide sequencing depth.

**Table S3.** HIGH-impact singleton variants (AC=1) identified in the Uruguayan cohort (n=50). AF_exp is the ancestry-weighted expected allele frequency (0.68×AF_EUR + 0.18×AF_AFR + 0.15×AF_AMR), derived from qpAdm admixture proportions. dbSNP_rs, dbSNP b156 identifier; Feature_ID, RefSeq transcript accession. HGVS.c reports the cDNA-level change and is populated for all variants; HGVSp reports the protein-level change and is populated only for variants with a translatable coding effect (missense, stop-gained, start-lost). GT, genotype; GP, maximum genotype posterior probability from GLIMPSE2 imputation.

**Figure S1.** Distinct allele-sharing patterns across reference populations at a 5% frequency threshold. UpSet plot of variants with allele frequency ≥5% in the Uruguayan cohort (URU) and each 1000 Genomes superpopulation (EUR, AMR, SAS, AFR, EAS). Horizontal bars (right) show the total number of variants passing the 5% threshold within each population (set size). Vertical bars (top) show the number of variants belonging exclusively to each population combination (distinct intersections, non-overlapping). Dot matrix indicates which populations define each intersection; connected dots denote a combination of populations sharing that variant set exclusively.

## Acknowledgments

We are indebted to the participating volunteers whose generosity and cooperation have made this study possible. We also acknowledge all the researchers of the Susan Komen Foundation research project (POP13620), nurses, doctors and researchers who contributed time and effort to this study.

## Ethics statement

All participants provided written informed consent prior to sample collection and to complete an interview-based questionnaire to record epidemiological information. All human samples included in this study were conducted in accordance with the Declaration of Helsinki and were approved by the Ethics Committee of the Facultad de Medicina, Universidad de la República, Uruguay (Reference numbers 071140-000439-06, 070153-000048-23).

## Availability of Data

Individual-level genotype data have been submitted to the European Genome-phenome Archive (EGA), and the accession number will be provided upon release. Access to the dataset will be controlled to protect participant privacy and comply with ethical and legal requirements. Researchers interested in using the data will be able to submit a data access request via the EGA platform, which will be evaluated by the Uruguayan Data Access Committee.

## Author Contributions

SP, MC, BB designed the study. BB, MC, MS, and JM coordinated volunteer recruitment, laboratory processing, and data entering. MC and LB carried out laboratory assays. SP, MC and BB analyzed the data. SP, MC and BB wrote the manuscript with contributions from CB and MS. All authors read and approved the final manuscript.

