## Supplementary figures and images for "The allelic architecture of the urban admixed Uruguayan population"

### Supplemental Figure 1

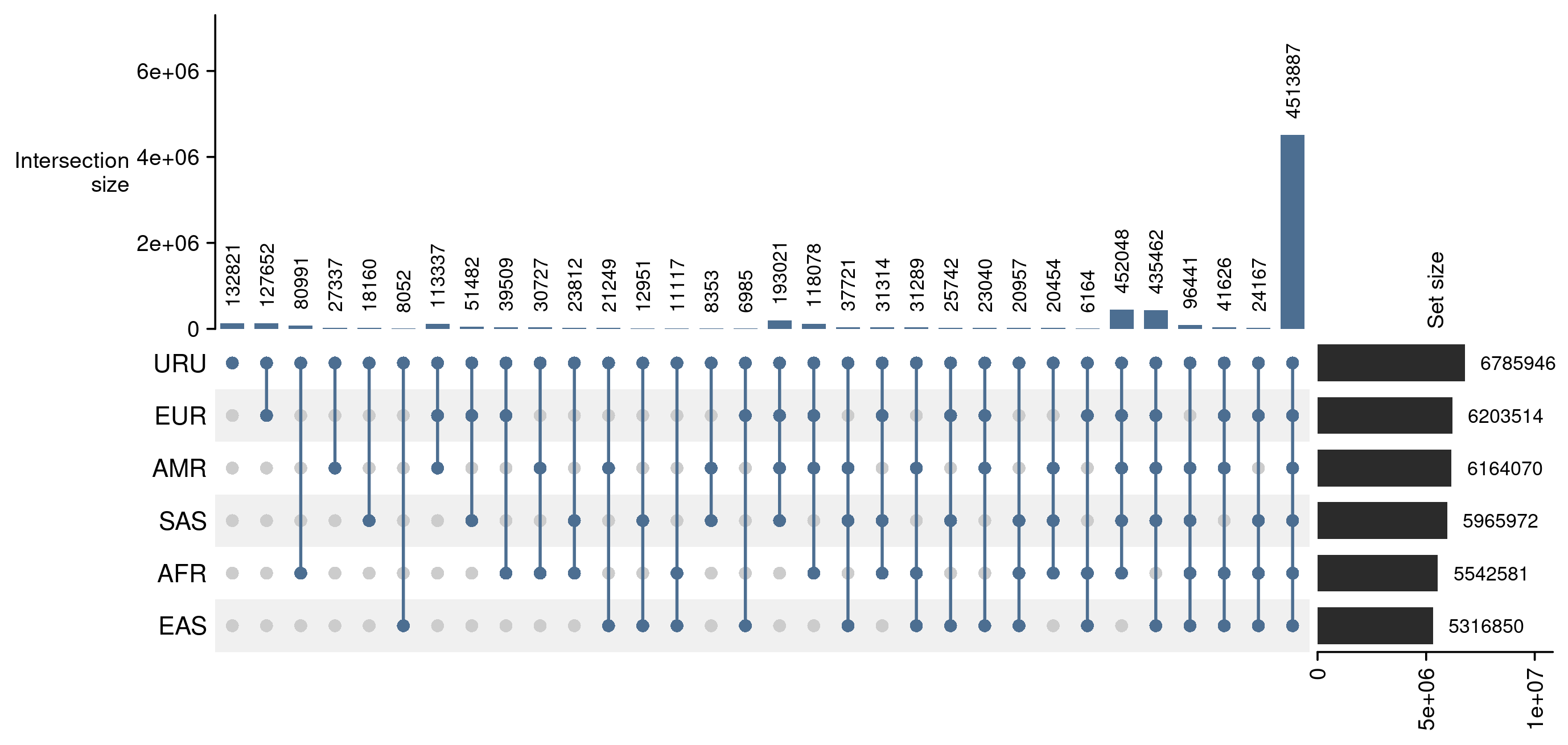
